# Latent-Aligned Multiview Geometry for Postural and Dynamic Gait Analysis

**DOI:** 10.64898/2026.12.19.775464

**Authors:** Nicholas J. Tustison, Brian B. Avants, Philip A. Cook, Ryan J. Lay, James R. Stone, James C. Gee

## Abstract

**Objective:** Markerless video yields complementary gait observations (e.g., 2D keypoints and body-part segmentations). Coordinating them in an invertible geometric space enables reconstructible templates, cross-view correspondence, and principled movement metrics without laboratory motion capture. We introduce a latent-aligned multiview normalizing flow framework for gait modeling.

**Methods:** In step 1, normalizing flows model single-frame keypoints and segmentations without phase supervision via exact likelihoods, VICReg alignment, and per-view principal component flow (PCF) regularization. To overcome orthogonalization complexity in high-dimensional input space, we employ exact Riemannian injective PCF (iPCF, *d* ∈ {16, 32}) on segmentations and compare with Glow (and RealNVP PCF against exact spline PCF on keypoints). In step 2, 1D convolutional flows model 20-sample keypoint and step-1 segmentation windows on Health&Gait (*n* = 398, subject-disjoint splits).

**Results:** Decoded bijective mean latents (Glow PCF) yield qualitatively sharp templates, short-span linear interpolation beats pixel and PCA baselines (soft Dice 0.590 vs. 0.569), and decoder pullback lengths track gait phase unsupervised (*ρ* = 0.490 vs. 0.317–0.337). Exact iPCF captures 95% variance at *d* = 32 (vs. 70% PCA), beats Gaussian baselines, cuts non-orthogonality 19–22× (113× pose), isolates unsupervised stride, stature (|*ρ*| = 0.94), and BMI (|*ρ*| = 0.80) contours, matches or exceeds Glow on anthropometry (sex AUC 0.994 at *d* = 16), and lowers pose interpolation error (9.49 vs. 12.74 px NF). In step 2, iPCF with temporal PCF cuts non-orthogonality 75%, eliminates overfitting (−0.154 bits/dim), and lifts strict cross-view retrieval to 55.7% top-1 (median rank 1.0, +5.7 points vs. Glow PCF, *p* = 0.015).

**Conclusion:** This open-source framework unites multiview bijective flows and iPCF for normative templates, interpretable postural geometry, and cross-view dynamic analysis.

## 1 Introduction

Human gait reflects the interaction between body morphology and coordinated movement. Markerless video provides a practical, low-cost means of observing this interaction in clinical and everyday environments, with keypoint detectors such as AlphaPose [1] capturing articulated posture and dense segmentation models such as DensePose [2] describing spatial body shape. As we demonstrate herein, coordinating these heterogeneous modalities within a unified probabilistic space can support normative atlas construction, cross-view correspondence, and quantitative movement tracking.

Treating human movement as a sequence of deforming shapes has a rich history in shape-space tracking [3, 4, 5, 6]. While musculoskeletal datasets such as AddBiomechanics [7, 8] and GaitDynamics [9] advance laboratory motion capture, Health&Gait pairs markerless video keypoints and body-part segmentations with anthropometric and instrument-derived gait parameters across 398 participants [10], enabling rigorous evaluation of representations learned solely from video.

Normalizing flows [11, 12] have been applied to human motion synthesis [13], pose anomaly detection [14], and supervised 3D pose recovery [15], alongside periodic motion autoencoders [16]. In parallel, Riemannian pullback geometry has been studied in deep generative models [17, 18], including variational autoencoders applied to human walking motion capture [19], though these geometric analyses have targeted single-view or non-invertible models rather than coordinated multiview video modalities. Unlike variational autoencoders or diffusion models, exact normalizing flows provide tractable densities and an explicit decoder Jacobian for round-trip reconstruction and pullback geometry. Coordinating multiple views while retaining invertibility can be achieved by retaining one flow per view and coupling projected features via VICReg [20, 21], a latent-aligned multiview normalizing (LAMNr) flow design [22]. However, isotropic flows leave local latent shear unconstrained, motivating per-view principal component flow (PCF) regularization [18].

Here we introduce a self-contained, open-source two-step multiview normalizing flow framework built on ANTsNormalizingFlows and ANTsTorch [23, 22]. In step 1, multiview normalizing flows model single-frame keypoints and segmentations without temporal or phase supervision, and are contrasted directly against exact Riemannian injective PCF (iPCF) and spline PCF to expose the trade-off between lossless pixel invertibility and compact, interpretable principal gait contours. In step 2, one-dimensional convolutional flows model 20-sample (15 Hz, 1.33 s) sequences of keypoints alongside segmentation latents derived from step 1 (Figure 1). Across Health&Gait, we evaluate decoded normative templates, linear posture interpolation, unsupervised pullback cycle metrics, principal gait-contour disentanglement, anthropometric probes, and strict cross-view temporal retrieval against observation-space baselines.

**Figure 1:**
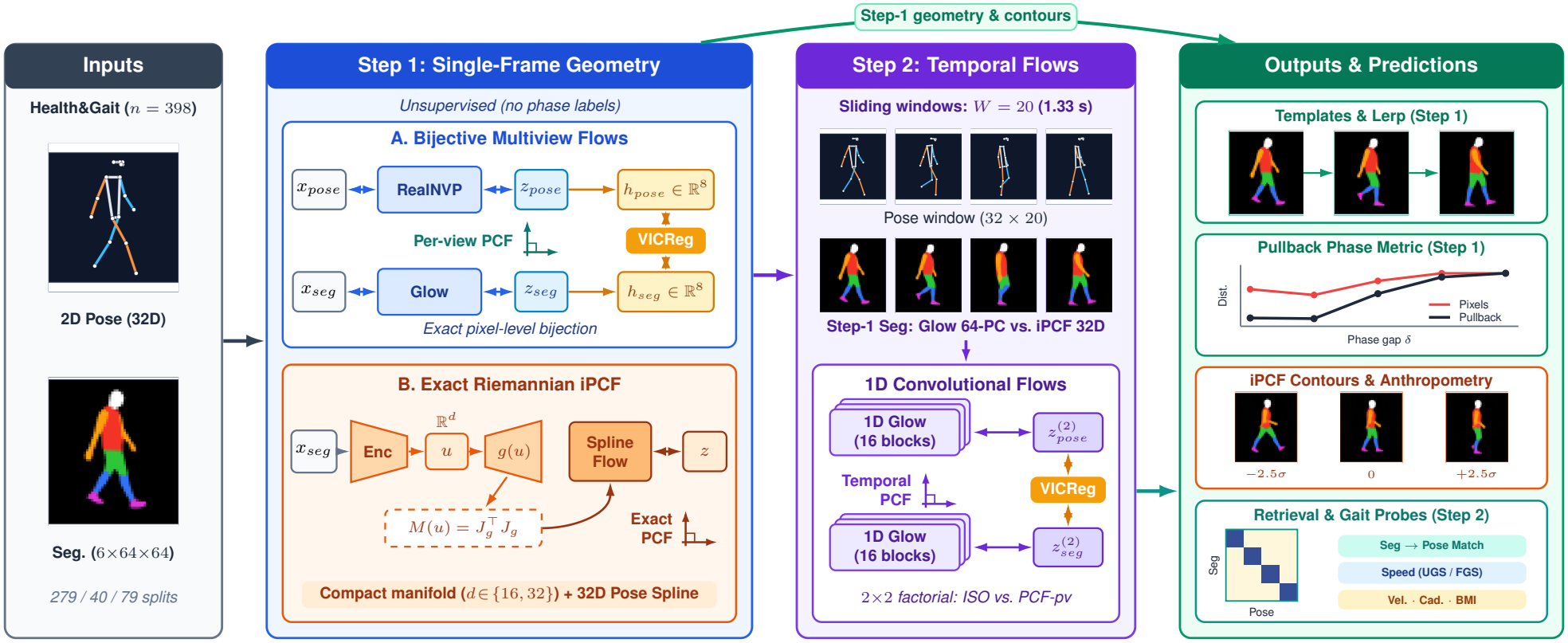
Overview of the proposed two-step multiview normalizing flow framework on Health&Gait (*n* = 398 participants across subject-disjoint 279/40/79 training, validation, and test splits). Inputs: Markerless walking videos supply paired pelvis-centered 2D pose skeletons (*x*_pose_ ∈ ℝ^32^ from AlphaPose) and six-part body segmentations (*x*_seg_ ∈ [0, 1]^6×64×64^ from DensePose) sampled across complete without-jacket (`WoJ`) gait cycles without phase labels. Step 1 (Single-Frame Geometry): Two complementary formulations are evaluated on identical frames. Branch A couples invertible RealNVP (pose) and multiscale Glow (segmentation) bijections (*x*_*v*_ ↔ *z*_*v*_, *v* ∈ {pose, seg}) through projected 8D VICReg alignment (*h*_pose_, *h*_seg_) and per-view stochastic principal component flow (PCF) regularization for exact pixel-level invertibility. Branch B embeds segmentations onto a smooth *d*-dimensional autoencoder manifold (*u* ∈ ℝ^*d*^, *d* ∈ {16, 32}) whose exact decoder pullback metric *M* (*u*) = *J*_*g*_ (*u*)^⊤^*J*_*g*_ (*u*) drives an exact Riemannian injective PCF (iPCF) spline flow (*z* ∈ ℝ^*d*^), paired with a matched 32D pose spline PCF. Step 2 (Temporal Flows): Sliding 20-sample (1.33 s) windows pair 32 × 20 pose trajectories with step-1 segmentation sequences (64-PC Glow vs. 32D iPCF) inside twin 16-block 1D Glow convolutional flows 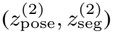 with 8D VICReg alignment and temporal PCF (2 × 2 factorial comparison of `ISO` vs. `PCF-pv`). Outputs and Predictions: Step 1 enables sharp normative templates, artifact-free interpolation, unsupervised pullback gait-phase metrics, disentangled principal gait contours (shown for stride across ±2.5*σ*), and anthropometric prediction, while step 2 supports strict cross-view `seg`→`pose` retrieval alongside walking-speed, OptoGait velocity/cadence, and dynamic anthropometric probes.

## 2 Methods

### 2.1 Study Design and Data

Our framework models paired video observations of posture and body shape across two steps: step 1 models individual frames across the gait cycle without temporal order or phase supervision (reserved strictly as evaluation metadata), and step 2 (Section 2.6) models 20-sample sequences with 1D convolutional flows. We use the publicly available Health&Gait dataset [10], which pairs 960 × 540 walking videos (17 COCO keypoints from AlphaPose and 14-part DensePose segmentations) with anthropometric and OptoGait/MuscleLAB gait measurements across 398 participants at usual (UGS) and fast (FGS) walking speeds. Participants are split subject-disjointly into training (*n* = 279), validation (*n* = 40), and test (*n* = 79) sets, with all normalizers, PCA bases, model selections, and probes fitted strictly on training/validation participants. Because several OptoGait recordings contain extreme values, gait-parameter probes are verified on both recorded values and values winsorized at the 1st–99th development percentiles (Supplementary Table S9).

### 2.2 Frame Selection and Canonicalization

Because the supplied keypoints lack confidence scores, frames are screened by geometric plausibility: all 17 joints must lie within the image, follow the expected vertical anatomical order, and maintain torso and leg lengths within 30% of pass medians, while segmentation masks must lie cleanly inside the analysis crop. All passes are canonicalized to a left-to-right walking direction by horizontally reflecting right-to-left passes about the pelvis and exchanging bilateral COCO keypoint indices. Both views are centered on the pelvis midpoint *c* = (*q*_Lhip_ + *q*_Rhip_)*/*2 without rescaling to a common stature, preserving apparent body size in image pixels.

#### Pose representation

Centered joint coordinates are 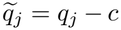. Since 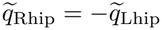, the two right-hip coordinates are omitted, yielding a 32-dimensional vector that is standardized per column before entering the pose flow. The omitted right hip is recovered algebraically after decoding.

#### Segmentation representation

A fixed 448 × 448-pixel crop centered on the pelvis is decoded into 14 DensePose part masks, retaining the largest connected component per part before merging bilateral limbs into six channels (head, torso, arms, thighs, lower legs, and feet, with implicit background). Merging left and right limbs was motivated by a 600-frame heel-strike audit showing roughly 15% side disagreement between DensePose and AlphaPose on lower-limb labels. Area averaging over 7 × 7 blocks (*Q* = 49 source pixels per block) produces a 6 × 64 × 64 tensor of body-part area fractions (24,576 coordinates).

#### Gait events and frame sets

Heel strikes are estimated from local maxima of horizontal ankle-to-pelvis displacement [24] with a 15-frame minimum separation per foot, defining gait phase *ϕ* ∈ [0, 1) between consecutive canonical right-foot events. Because exact bijections preserve visual appearance by construction, clothing (jacket) invariance is outside the scope of this study, and all primary whole-cycle and step-2 analyses use without-jacket (`WoJ`) data. Sampling every second frame within complete `WoJ` gait cycles (15 Hz) yields 55,411 paired frames across all 398 participants (39,182 training, 5,583 validation, and 10,646 test frames, with every participant contributing both UGS and FGS passes). A complementary heel-strike cohort (18,094 paired frames across the same 398 participants) is used to calibrate per-view PCF weights in a three-way ablation (Supplementary Tables S2–S3).

### 2.3 Continuous Density Modeling and Dequantization

Each view *v* ∈ {pose, seg} has an invertible flow 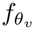 mapping preprocessed observations *x*^(*v*)^ to latent coordinates *z*^(*v*)^ of identical dimension [25, 26]:

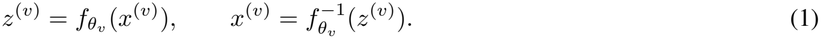

With base density 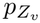, the exact continuous log-density is

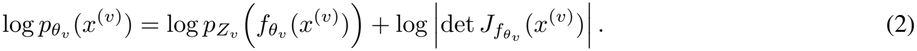

To model discrete segmentation area fractions *n/Q* (*n* ∈ {0, …, *Q*}) continuously, each entry is uniformly dequantized during training [27]:

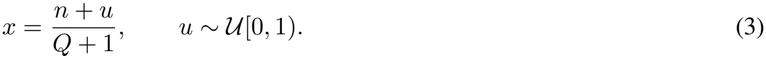

All held-out evaluations, including segmentation bits per dimension (bpd), encode at bin centers (*u* = 0.5) so that each frame has a unique latent coordinate. Reported segmentation bpd values are therefore point densities at bin centers rather than dequantized likelihoods: unlike the expected dequantized bpd, they are not bounded below by − log_2_(*Q* + 1) ≈ −5.64 [28, 27], and they are used strictly for paired comparisons between models evaluated on identical inputs.

### 2.4 Multiview Architecture, Alignment, and Per-View PCF

The step-1 pose flow maps the 32-dimensional keypoint vector through a 32-block tabular RealNVP with a diagonal Gaussian base distribution [25] (270,400 parameters). The step-1 segmentation flow maps the 6 × 64 × 64 area-fraction tensor through a three-level multiscale Glow with 16 steps per level, 128 hidden channels, scale cap 3.0, and a Glow-specific learned base distribution [26] (5,841,936 parameters), retaining all 24,576 multiscale latent coordinates across levels of shape 96 × 8 × 8, 24 × 16 × 16, and 12 × 32 × 32.

To coordinate the two flows without sacrificing invertibility (the LAMNr formulation [22]), view-specific two-layer multilayer perceptron (MLP) projectors (hidden width 32, output dimension 8) map latent summaries into a shared aligned space *h*^(*v*)^ ∈ ℝ^8^ while leaving the complete latents untouched for exact inversion. The pose projector reads all 32 pose latent coordinates directly, whereas the segmentation projector reads 528 spatially pooled multiscale features formed by 2 × 2 adaptive average pooling across all three Glow levels ((96 + 24 + 12) × 2 × 2 = 528). Paired views are trained jointly by minimizing the sum of per-view negative log-likelihoods in bits per dimension, 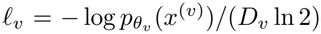, plus a ramped VICReg alignment penalty [20]:

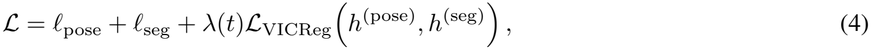

where ℒ_VICReg_ combines mean-squared invariance between paired projections (weight 10.0), a per-dimension hinge variance floor with target standard deviation *γ* = 1.0 (weight 10.0), and off-diagonal covariance decorrelation (weight 1.0), weighted overall by *λ*(*t*) ramped linearly to 3 × 10^−3^.

#### Per-view principal component flow regularization

An isotropic flow leaves local latent rotations and shear unconstrained, allowing the encoder Jacobian 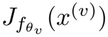 to couple distinct observation directions. Following Cunningham et al. [18], we penalize Jacobian non-orthogonality in bits per dimension:

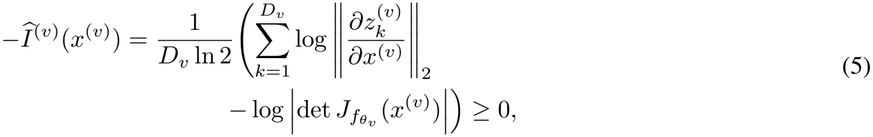

where −*Î* ^(*v*)^ = 0 if and only if the rows of 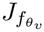 are mutually orthogonal (equivalently, decoder Jacobian columns act along orthogonal directions in observation space). Because heterogeneous views differ widely in dimensionality (*D*_pose_ = 32 vs. *D*_seg_ = 24,576), we extend Eq. 4 with per-view weights *α*_*v*_:

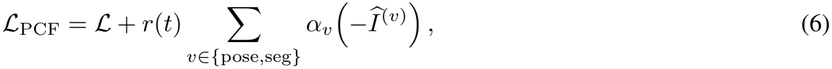

where *r*(*t*) ramps linearly from 0 to 1 over warm-up. During training, −*Î*^(*v*)^ is estimated stochastically by sampling *d*_*v*_ latent coordinates per scale level via vector–Jacobian products in float32 on 8 samples per batch, evaluated lazily every 4 iterations with 4× scaling to preserve the expected gradient.

#### Step-1 training protocol

Two matched whole-cycle `WoJ` models are trained for 75,000 iterations on a single GPU (batch size 64, learning rate 5 × 10^−5^ with 5,000 warm-up iterations, weight decay 10^−5^, gradient clip 0.2, bfloat16 mixed precision, exponential moving average (EMA) decay 0.9997, VICReg weight 3 × 10^−3^ after 5,000 warm-up steps, no additive pose noise, and a fixed internal validation split holding out 12.5% of development participants): an isotropic baseline (`ISO`, *α*_*v*_ = 0) and a per-view PCF model (`PCF-pv`, *α*_pose_ = 0.1, *d*_pose_ = 1 and *α*_seg_ = 0.5, *d*_seg_ = 2, calibrated from the three-way heel-strike ablation in Supplementary Tables S2–S3). All step-1 analyses use EMA weights at 75,000 iterations. Across 512 test frames, round-trip root-mean-square error (RMSE) is below 10^−6^ in standardized pose units (*<* 2 × 10^−5^ px) and 4.8 × 10^−7^–6.1 × 10^−7^ for segmentation. Downstream step-1 analyses use the complete 24,576D latent for decoding and cycle geometry and 528D all-pooled latents for anthropometric probes.

### 2.5 Exact Riemannian Injective PCF and Pose Spline PCF

In a 24,576-dimensional bijective segmentation flow, almost all latent axes absorb off-manifold boundary variance, diluting the stochastic, coordinate-sampled orthogonality penalty [18] and preventing direct interpretation of individual coordinates.

Following the two-part Riemannian injective PCF construction of Cunningham et al. [18], we evaluate a low-dimensional manifold alternative (iPCF) on the exact same `WoJ` partition for *d* ∈ {16, 32}. First, a smooth per-sample 2D convolutional autoencoder (GroupNorm, SiLU activations, bilinear upsampling, sigmoid output, and no batch normalization or skip connections across the *d*-dimensional bottleneck, base width 32, 30 epochs, AdamW learning rate 2 × 10^−3^) learns a smooth immersion *g* : ℝ^*d*^ → [0, 1]^6×64×64^ with bottleneck embedding *u* ∈ ℝ^*d*^. Because *g* is smooth and sample-independent, the exact image-space pullback metric *M* (*u*) = *J*_*g*_(*u*)^⊤^*J*_*g*_(*u*) ∈ ℝ^*d*×*d*^ can be computed via reverse-mode and forward-mode automatic differentiation on subject-balanced subsets (8,000 training, 1,600 validation, and 1,600 test frames).

Second, after applying a fixed random orthogonal rotation *R* ∈ *O*(*d*) to avoid inheriting encoder coordinate ordering, an 8-layer bijective rational-quadratic neural spline flow [29] (hidden width 48, 8 bins, linear tails outside [−6, 6]) maps a standard Gaussian prior *z* ∼ *N* (0, *I*_*d*_) onto the rotated manifold coordinates *u*_rot_ = *Ru*. Factorizing the rotated metric *M*_rot_ = *A*^⊤^*A* yields both the exact Riemannian manifold log-likelihood

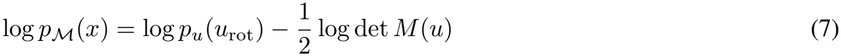

and the exact non-orthogonality penalty −*Î*_P_ (*x*) of the composed decoder Jacobian 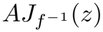 without stochastic trace approximation. Training minimizes (− log *p*_M_ + *α*(−*Î*_P_))*/d* for 80 epochs (15-epoch warm-up) across *α* ∈ {0, 1, 5}, where *α* = 0 defines the matched injective normalizing flow (iNF) baseline on the identical frozen manifold. For 32-dimensional keypoints (*M* = *I*_32_), we apply global isometric scalar normalization (preserving Euclidean pixel geometry up to one scalar) and train an 8-layer spline flow (width 64) over the same *α* ∈ {0, 1, 5}. Exact contour alignment is audited on held-out test frames via the cosine similarity matrix 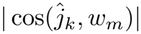 between unit flow-contour tangents 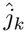 (ordered by mean pullback stretch 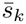) and true principal pullback eigendirections *w*_*m*_, summarized by its mean diagonal and top-5 diagonal alignment, alongside a zero-supervision audit of each contour against half-cycle phase, walking speed, height, weight, body mass index (BMI), and sex.

### 2.6 Step-2 Window-Level Dynamic Model

Step 2 models short sequences of *W* = 20 consecutive whole-cycle `WoJ` samples (15 Hz, 1.33 s, stride 4 samples, 80% overlap) from uninterrupted segments within a single pass. Across all 398 participants, 1,482 uninterrupted segments of at least 20 samples yield 6,929 `WoJ` windows (4,944 training across 279 participants, 697 validation across 40, and 1,288 test across 79, with 1,685 fast-walking windows and 73/79 test participants having both speeds). Since the median gait cycle spans 15.0 samples, a 20-sample window covers a median of 1.33 cycles.

The pose window is a 32 × 20 tensor of standardized pelvis-centered keypoints (640 coordinates). For the segmentation window, each frame is encoded at bin centers (*u* = 0.5) by the step-1 `PCF-pv` Glow. Comparing all three Glow levels strictly on the 40 validation participants (zero test-set inspection, Supplementary Table S1) confirmed that the coarsest level L0 (96 × 8 × 8) retained 66.1% of standardized variance in 64 principal components (vs. ≤ 17.5% for L1/L2) and outperformed finer levels on every validation speed and anthropometry metric. Training-fitted standardization (standard deviation floored at 5% of its median) and 64-component PCA yield a 64 × 20 segmentation window tensor (1,280 coordinates). To eliminate this non-invertible PCA truncation and test whether step-1 manifold orthogonalization benefits temporal modeling, we also construct a matched 32×20 segmentation window tensor directly from the 32 stretch-ordered iPCF (*d* = 32, *α* = 5) contour coordinates on the exact same 6,929 windows, halving the step-2 segmentation flow parameter count (251,136 vs. 500,224 parameters) and forming a controlled 2 × 2 factorial design across step-1 representation (`Glow` 64-PC vs. iPCF 32D) and step-2 regularization (`ISO` vs. `PCF-pv`, and 40,000-iteration training protocol).

Each step-2 view uses a one-dimensional convolutional flow comprising 16 1D Glow block steps (per-channel ActNorm, invertible 1 × 1 channel-mixing convolution, and zero-padded 1D convolutional affine coupling with 64 hidden channels, kernel size 3, and log-scale cap 3.0), adapting 2D Glow [26] to temporal sequences in the spirit of 1D flow architectures [30, 31, 13, 14]. The pose and segmentation flows contain 251,136 and 500,224 parameters. Projectors map latents pooled to 16 temporal bins into 8D VICReg embeddings. Two matched `WoJ` models are trained for 40,000 iterations on identical data order and splits (single GPU, batch size 64, 2,000-iteration learning-rate and alignment warm-up): `ISO` (3.8 h) and `PCF-pv` (4.6 h, *α*_pose_ = 0.1, *α*_seg_ = 0.2, *d* = 2, 2,000-iteration PCF warm-up). At 40,000 iterations, round-trip RMSE in standardized units improved by roughly 20% under `PCF-pv` (pose 1.52×10^−4^ → 1.20×10^−4^, segmentation 4.09×10^−3^ → 3.26 × 10^−3^).

### 2.7 Evaluation Protocols

All step-1 geometric statistics, PCA bases, and predictors are fitted strictly on the 279 training participants (39,182 frames) and evaluated on the 79 test participants (10,646 frames).

#### References and interpolation

Euclidean phase references decode ten bin-mean latents 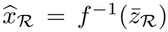 and are compared against radially rescaled means, decoded origin *f* ^−1^(0), population mean *f* ^−1^(*µ*), and direct pixel averages via soft Dice, hard Dice (0.5), RMSE, and binary pixel entropy (bits). Linear (Lerp) latent interpolation is evaluated at *α* ∈ {0.25, 0.50, 0.75} across 790 held-out quintets (up to 10 per test participant) over 8- and 16-frame spans of the original 30 Hz video (0.27 and 0.53 s, i.e., 4 and 8 samples at 15 Hz) against observation and 256-PC Lerp, scoring keypoints by mean per-joint position error (MPJPE, px) and percentage of correct keypoints within 5% of body height (PCK).

#### Cycle organization and probes

Because bilateral limb masks are merged, circular phase gap Δ*ϕ*_*ij*_ is folded to half a cycle:

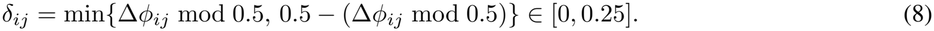

Across 1,975 within-cycle test pairs (up to 25 per test participant), Spearman correlation with *δ*_*ij*_ compares latent Euclidean, pixel, 64-PC, and *K* = 8-segment straight-path decoder pullback path lengths [17]:

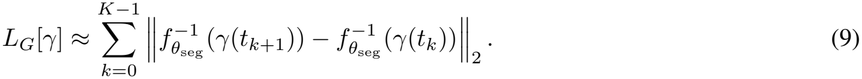

Step-1 anthropometric probes fit ridge regression (and logistic regression for sex area under the ROC curve (AUC)) on subject-averaged latents across the 319 development participants. Step-2 evaluation across all 1,288 test windows measures −*Î* (240 windows, 16 draws × 2 repeats), full-test bpd, strict `seg`→`pose` retrieval excluding same-pass windows (chance median rank 641.5), and 64-PC downstream probes for walking speed, OptoGait velocity/cadence, within-subject speed change, and anthropometry. All confidence intervals (CIs) and paired contrasts use 1,000–4,000 subject-level cluster bootstrap resamples.

## 3 Results

Our evaluation across Health&Gait establishes three main findings of practical relevance to markerless gait analysis. First, operating in the invertible latent space of multiview bijective flows produces anatomically sharp normative templates, ghost-free posture interpolation, and an unsupervised movement metric that tracks gait-cycle progression where pixel and PCA distances saturate. Second, replacing 24,576-dimensional bijective segmentation with exact Riemannian injective PCF (iPCF) on a smooth 16–32D manifold resolves high-dimensional orthogonalization, isolating unsupervised stride, stature, and body-habitus contours while matching or exceeding Glow on anthropometric probes. Third, combining step-1 iPCF coordinates with step-2 temporal PCF regularization eliminates overfitting and yields a super-additive gain in strict cross-view dynamic retrieval across unseen walking passes. Detailed breakdowns and paired bootstrap tables are provided in the Supplementary Material.

### 3.1 Decoded Population, Group, and Phase References

Figure 2 shows segmentation references decoded from all 279 training participants (39,182 `WoJ` frames, 3,415–4,390 per phase bin) using the whole-cycle `PCF-pv` model at 75,000 iterations. Direct observation averages produced blurred silhouettes with diffuse arm halos and smeared feet at every phase (pixel binary entropy 0.0313 bits), while the global pixel mean washed out the moving limbs and feet into a diffuse haze (bottom row). Decoding Euclidean phase-bin mean latents yielded crisp, anatomically ordered silhouettes (0.0135 bits for `PCF-pv`, 0.0130 bits for `ISO`) that tracked the full gait cycle, with legs separated near *ϕ* ≈ 0.05 and 0.55 and aligned near 0.35 and 0.85. Both the decoded origin *f* ^−1^(0) and population mean *f* ^−1^(*µ*) were complete walkers, and speed-specific references (UGS and FGS) remained sharp across all bins. Across all 10,646 held-out test frames (Supplementary Table S4), decoded latent references substantially outperformed pixel averages on soft Dice (0.520 vs. 0.489) and hard Dice (0.511 Euclidean and 0.516 radial vs. 0.408), although the pixel mean, which minimizes squared error by construction, retained lower RMSE (0.0712 vs. 0.0847); `PCF-pv` slightly exceeded `ISO` on Euclidean references (paired Δ = +0.0025, *p <* 0.001).

**Figure 2:**
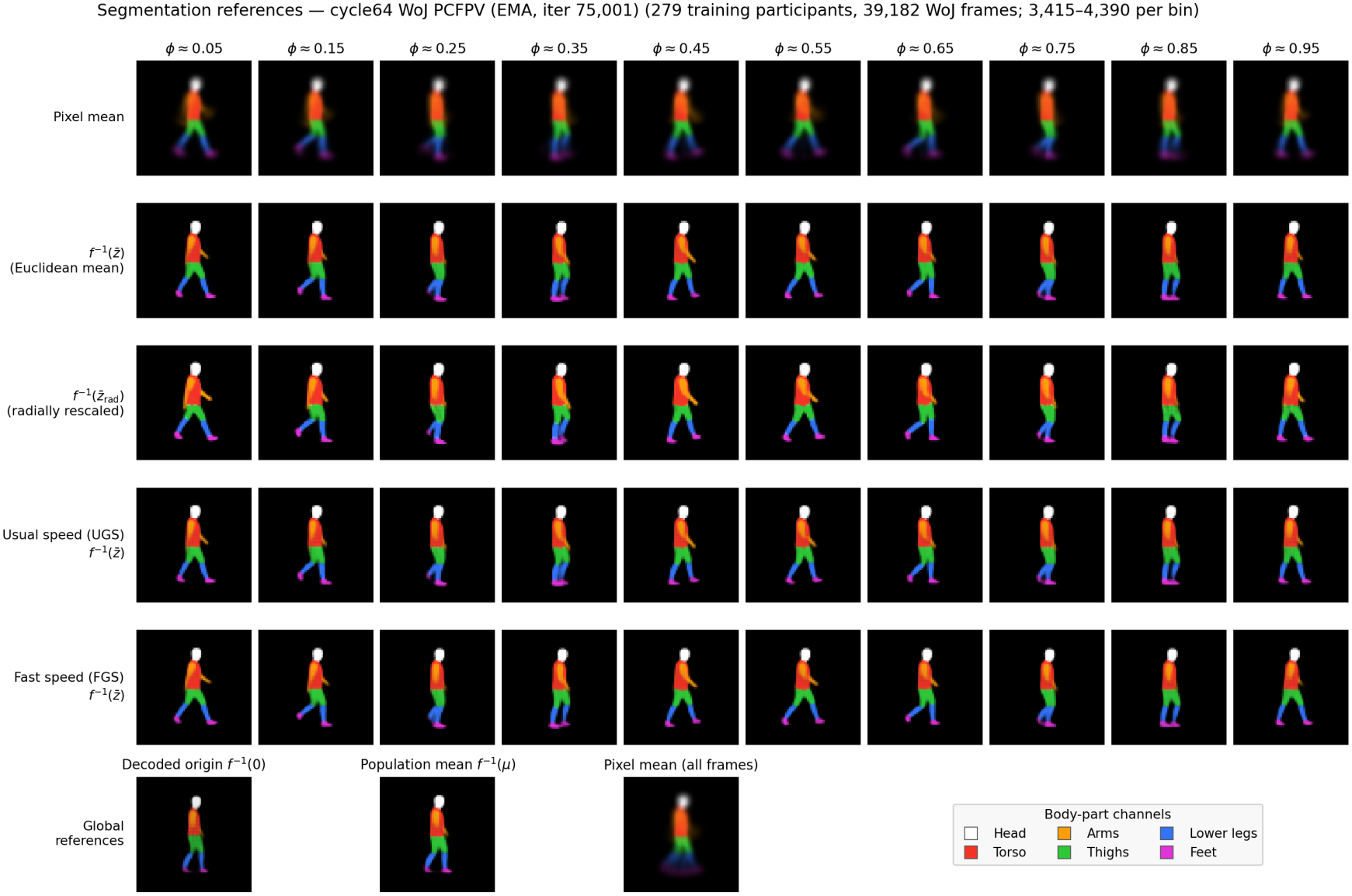
Segmentation references from all 279 training participants (39,182 `WoJ` frames, 3,415–4,390 per bin), whole-cycle `PCF-pv` model at 75,000 iterations (EMA weights). Rows, top to bottom: direct pixel mean, decoded Euclidean mean 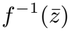, radially rescaled mean latent, and speed-specific Euclidean means (UGS, FGS). Bottom: decoded origin *f* ^−1^(0), population mean *f* ^−1^(*µ*), and direct pixel mean across all frames.

### 3.2 Interpolation Between Observed Postures

Held-out interpolation was evaluated at *α* ∈ {0.25, 0.50, 0.75} across 790 test quintets (Figure 3, full 8-frame and 16-frame metrics in Supplementary Table S5). Over the 8-frame quarter-cycle span (median Δ*ϕ* = 0.276), linear latent interpolation (Lerp) outperformed direct pixel and 256-PC baselines in segmentation soft Dice (0.590–0.591 vs. 0.569 and 0.561, paired Δ = +0.021, *p <* 0.001), hard Dice (0.586–0.587 vs. 0.572), and boundary entropy (0.0121–0.0125 vs. 0.0165 bits), eliminating double-legged ghosting (Figure 3), although pixel and PCA Lerp retained slightly lower RMSE (0.0721 and 0.0702 vs. 0.0737–0.0740), consistent with squared-error blending producing blurred but low-RMSE images. Over the 16-frame half-cycle span, soft Dice converged (0.496) while latent Lerp retained higher hard Dice (0.490 vs. 0.480) and sharper boundaries, whereas direct keypoint Lerp was marginally better for pose at this span (16.13 vs. 16.26 px). In the pose view (8-frame span), `PCF-pv` Lerp achieved the lowest error (9.55 px, PCK 84.0%), significantly beating `ISO` Lerp (9.77 px) and direct keypoint Lerp (9.83 px, both *p <* 0.001) with zero divergent decodes.

**Figure 3:**
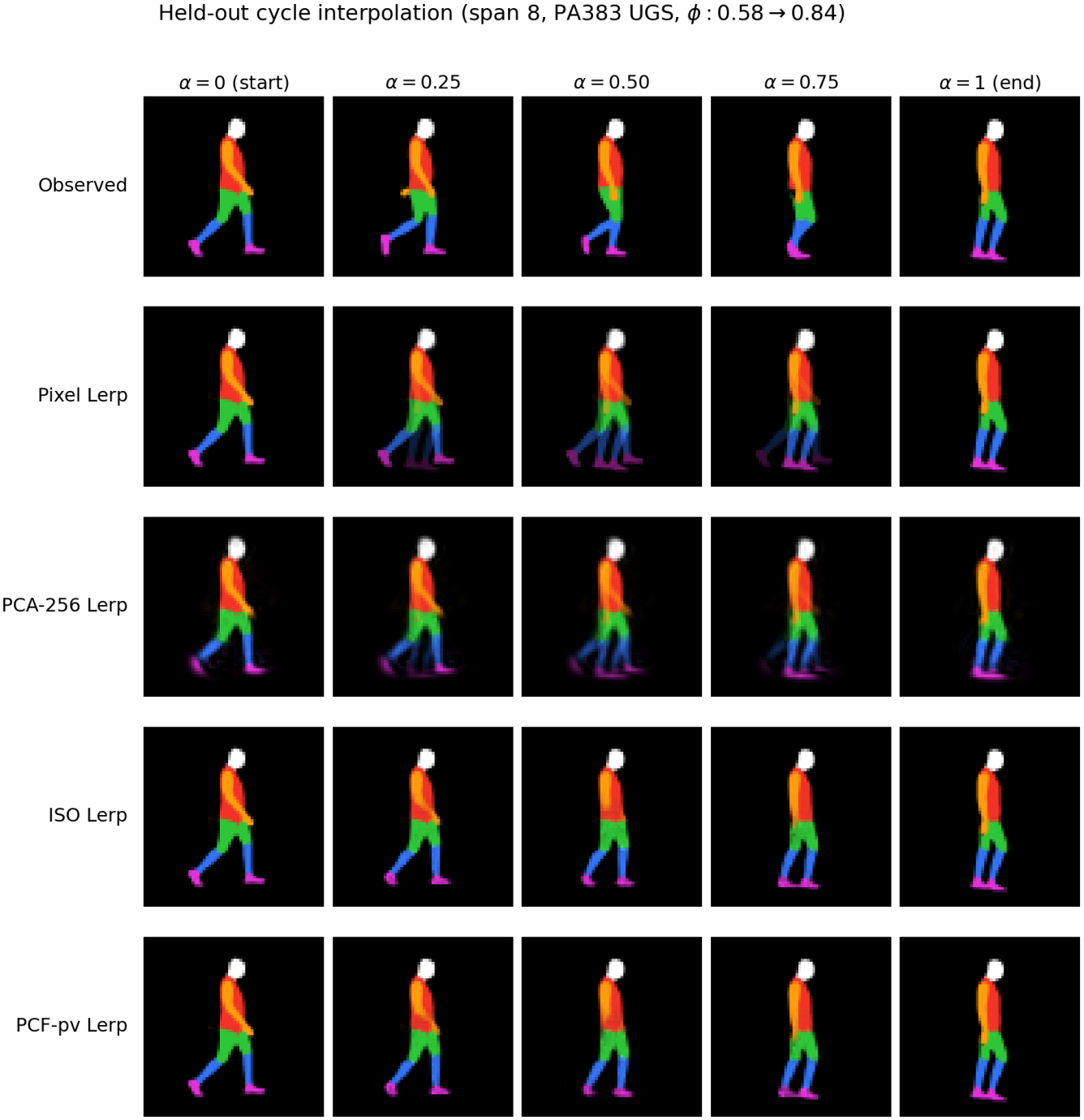
Representative held-out 8-frame linear interpolation (participant PA383, UGS, *ϕ* : 0.58 → 0.84). Pixel and PCA-256 Lerp blend endpoints into ghosted limbs, whereas decoded latent paths (`ISO` and `PCF-pv`) remain anatomically sharp.

### 3.3 Cycle Organization and Trajectory Length

In markerless video without foot-switch or phase sensors, quantifying how far two postures lie apart in the gait cycle is challenging because raw pixel and PCA distances saturate as soon as swinging limbs cease to overlap. Across 1,975 within-cycle test pairs (Figure 4 and Supplementary Table S6), integrating anatomical displacement along straight decoded latent paths (decoder pullback length) tracked half-cycle phase separation far more faithfully (*ρ* = 0.490, within-subject median 0.535) than observation-space baselines (0.337 for 64 PCs and 0.317 for pixels, paired Δ*ρ* = +0.153 and +0.173, both *p <* 0.001) or Euclidean latent distance (0.084). `PCF-pv` and `ISO` performed identically on pullback length (Δ*ρ* = +0.001).

**Figure 4:**
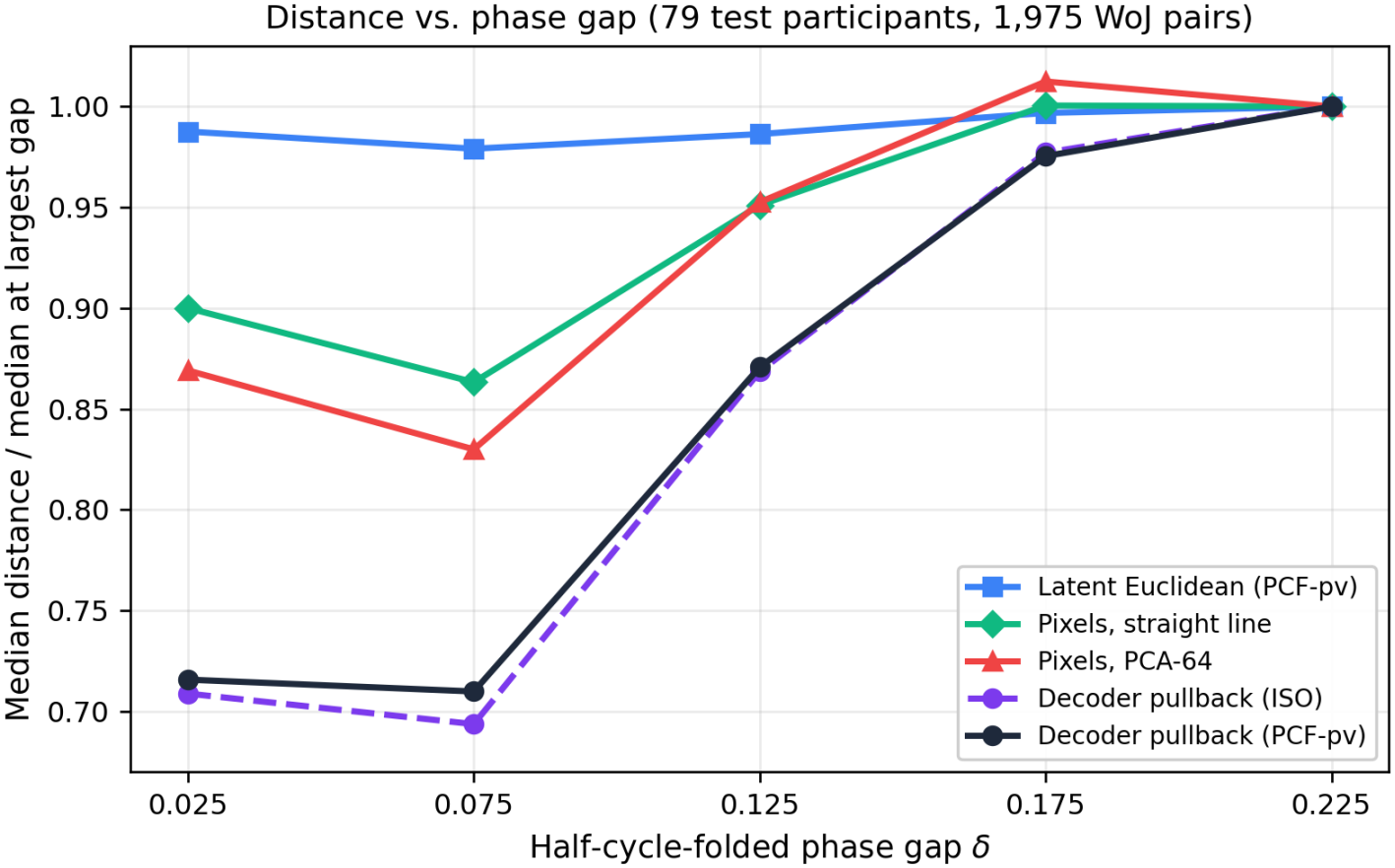
Unsupervised distance profiles across five half-cycle phase-gap bins (*δ*), normalized to the largest-gap bin (79 test participants, 1,975 `WoJ` pairs). Euclidean latent distance stays nearly flat because whitening weights boundary noise equally with limb motion, whereas pixel and PCA-64 distances already reach 87–90% of their largest-gap value at the smallest gap. Decoder pullback length along straight latent paths (`PCF-pv` solid, `ISO` dashed) stays low across the two smallest gap bins and then rises steadily toward opposite half-cycle postures without phase supervision.

In the five-bin profiles (Figure 4), pixel and PCA distances already reached 87–90% of their largest-gap value at the smallest gap, whereas pullback length stayed near 70% across the two smallest gap bins and then rose steadily to the largest gap, providing an unsupervised geometric measure of gait-cycle progression.

### 3.4 Step-1 Per-View PCF and Anthropometric Probes

In the three-way heel-strike calibration ablation (Supplementary Tables S2–S3), uniform PCF (*α* = 0.1) eliminated pose overfitting and cut pose −*Î* by 56% but left the 24,576-dimensional segmentation flow almost unchanged (−7%). Raising the segmentation weight fivefold in `PCF-pv` doubled segmentation orthogonalization (−17%), halved VICReg projection MSE, and delivered significant paired gains over `PCF-unif` on weight and BMI probes.

On the matched whole-cycle `WoJ` models at 75,000 iterations (full diagnostics and paired CIs in Supplementary Table S7), `PCF-pv` cut pose −*Î* by 62% (0.772 → 0.293) while slightly improving held-out pose density (0.516 → 0.510 bpd), reduced segmentation −*Î* by 12% (0.072 → 0.063, +0.015 bpd), and cut test VICReg projection MSE by 47% (0.117 → 0.063). On held-out anthropometry (79 participants), `PCF-pv` delivered significant paired gains over `ISO` in *z*_seg_ weight (0.794 → 0.831, *p* = 0.043) and BMI (0.729 → 0.778, *p* = 0.007) as well as *z*_pose+seg_ weight (0.806 → 0.834, *p* = 0.049) and BMI (0.745 → 0.785, *p* = 0.009), while combined height (0.903) and sex AUC (0.969) exceeded the combined raw baselines (0.871 and 0.939; raw pose alone reached sex AUC 0.972). Direct `raw_seg` remained linearly stronger for weight (0.890) and BMI (0.858).

### 3.5 Bijective vs. Exact Riemannian Injective PCF

Moving segmentation onto a smooth low-dimensional manifold transformed orthogonalization and interpretability (Figure 5, Table 1, and Supplementary Table S8). On all 10,646 test frames, the smooth convolutional autoencoder captured 90.0% of variance at *d* = 16 and 95.0% at *d* = 32 (hard Dice 0.913 and 0.943 vs. 0.715 and 0.807 for image-space linear PCA), with well-conditioned pullback metrics (median cond(*M*_*i*_) of 22.9 and 94.1). Relative to iNF (*α* = 0), iPCF (*α* = 5) cut *I*_P_ */d* by 22.3× at *d* = 16 and 18.7× at *d* = 32 (113× on 32D pose splines), turning unaligned flow axes into sharp diagonal contour-to-eigendirection matrices (Figure 5a). Remarkably, moderate regularization (*α* = 1) improved held-out test manifold log-likelihood across all three models (Supplementary Table S8), confirming a genuine regularization benefit, whereas stronger regularization (*α* = 5) traded a small amount of segmentation likelihood for orthogonality (test log *p*_ℳ_ */d* of −2.580 vs. −2.533 at *d* = 16 and −1.766 vs. −1.740 at *d* = 32, relative to iNF).

**Table 1:**
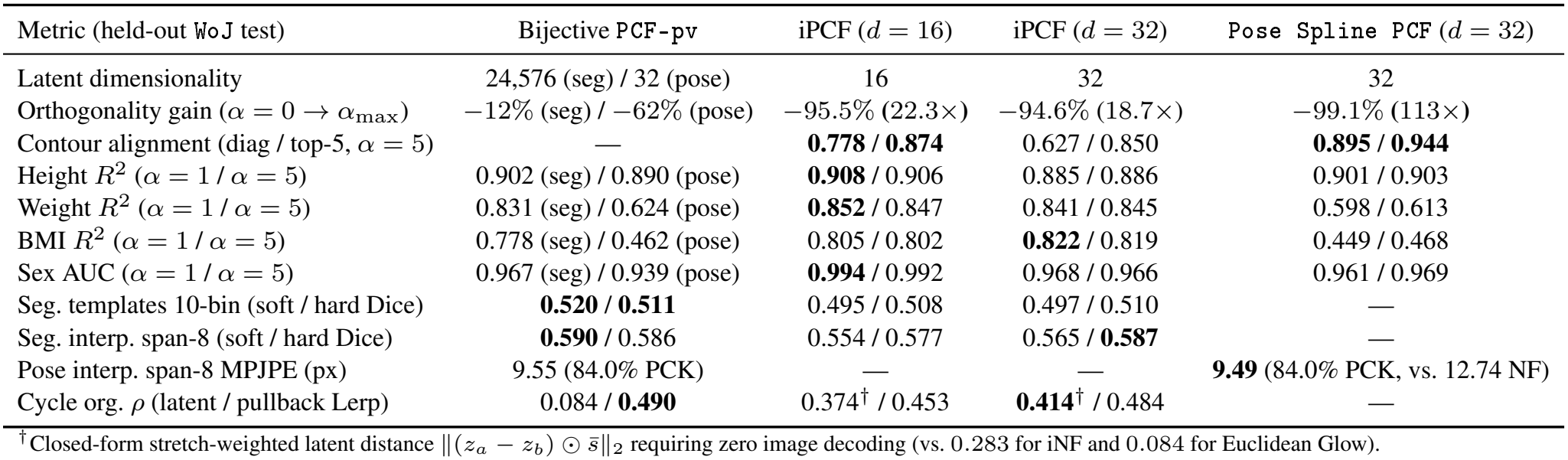
Head-to-head step-1 comparison on `cycle64 WoJ`: bijective `Glow/RealNVP PCF-pv` vs. exact Riemannian iPCF (*d* = 16, 32) and 32D `Pose Spline PCF`. Anthropometry reports 79-subject test *R*^2^ (Sex AUC), showing *α* = 1 / *α* = 5 where distinct. Bold marks the best learned representation per row.

| Metric (held-out WoJ test) | Bijective PCF-pv | iPCF (*d* = 16) | iPCF (*d* = 32) | Pose Spline PCF (*d* = 32) |
|---|---|---|---|---|
| Latent dimensionality | 24,576 (seg) / 32 (pose) | 16 | 32 | 32 |
| Orthogonality gain (*α* = 0 → *α*<sub>max</sub>) | −12% (seg) / −62% (pose) | −95.5% (22.3×) | −94.6% (18.7×) | −99.1% (113×) |
| Contour alignment (diag / top-5, *α* = 5) | — | **0.778** / **0.874** | 0.627 / 0.850 | **0.895** / **0.944** |
| Height *R*<sup>2</sup> (*α* = 1 / *α* = 5) | 0.902 (seg) / 0.890 (pose) | **0.908** / 0.906 | 0.885 / 0.886 | 0.901 / 0.903 |
| Weight *R*<sup>2</sup> (*α* = 1 / *α* = 5) | 0.831 (seg) / 0.624 (pose) | **0.852** / 0.847 | 0.841 / 0.845 | 0.598 / 0.613 |
| BMI *R*<sup>2</sup> (*α* = 1 / *α* = 5) | 0.778 (seg) / 0.462 (pose) | 0.805 / 0.802 | **0.822** / 0.819 | 0.449 / 0.468 |
| Sex AUC (*α* = 1 / *α* = 5) | 0.967 (seg) / 0.939 (pose) | **0.994** / 0.992 | 0.968 / 0.966 | 0.961 / 0.969 |
| Seg. templates 10-bin (soft / hard Dice) | **0.520** / **0.511** | 0.495 / 0.508 | 0.497 / 0.510 | — |
| Seg. interp. span-8 (soft / hard Dice) | **0.590** / 0.586 | 0.554 / 0.577 | 0.565 / **0.587** | — |
| Pose interp. span-8 MPJPE (px) | 9.55 (84.0% PCK) | — | — | **9.49** (84.0% PCK, vs. 12.74 NF) |
| Cycle org. *ρ* (latent / pullback Lerp) | 0.084 / **0.490** | 0.374<sup>†</sup> / 0.453 | **0.414**<sup>†</sup> / 0.484 | — |

<sup>†</sup>Closed-form stretch-weighted latent distance ‖(*z*<sub>*a*</sub> − *z*<sub>*b*</sub>) ⊙ *s̄*‖<sub>2</sub> requiring zero image decoding (vs. 0.283 for iNF and 0.084 for Euclidean Glow).

**Figure 5:**
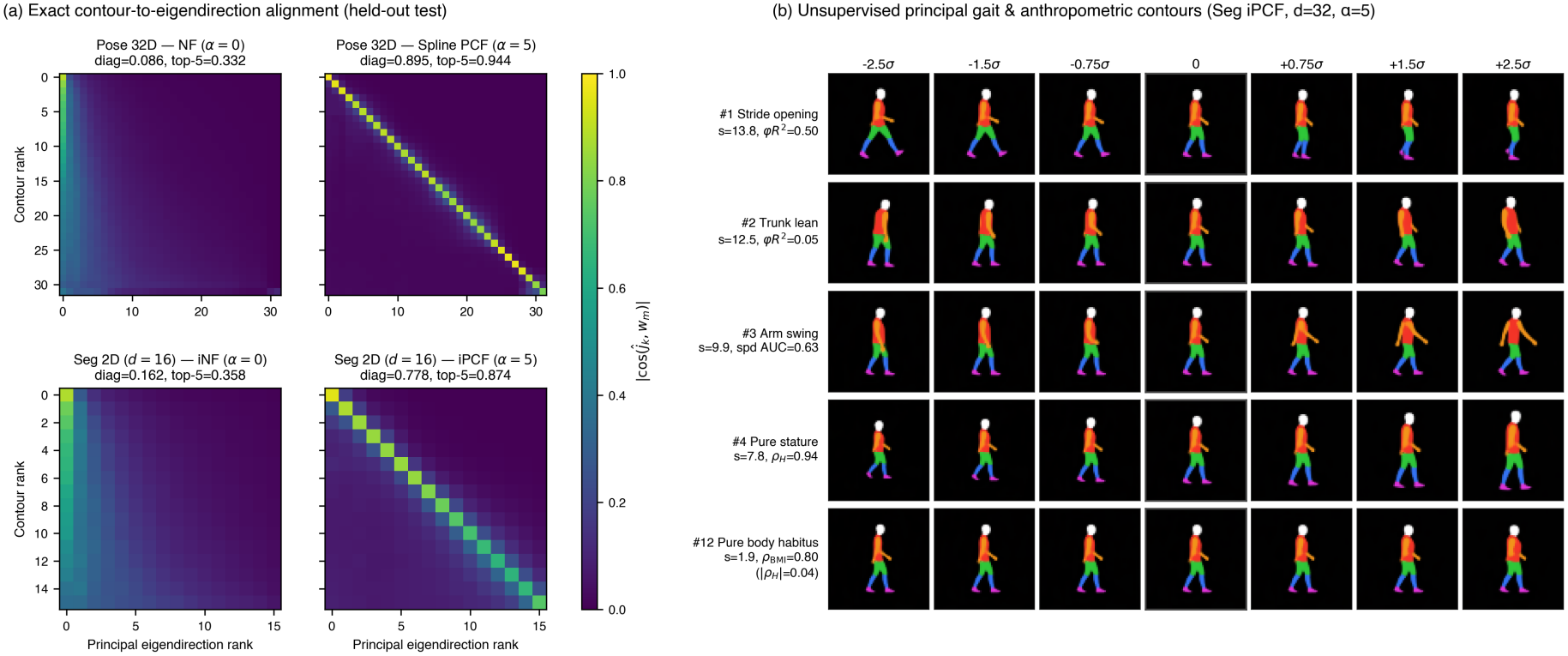
Exact Riemannian injective PCF (iPCF) and 32D pose spline PCF on held-out `cycle64 WoJ` test frames. (a) Cosine-alignment matrices 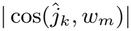 between stretch-ranked flow contours and true principal pullback eigendirections for 32D pose spline flows (top) and 2D segmentation iPCF (*d* = 16, bottom), comparing unregularized (`NF`/iNF, *α* = 0) against PCF (*α* = 5). (b) Decoded traversals (±2.5*σ*) along five unsupervised principal contours of Seg iPCF (*d* = 32, *α* = 5), isolating stride opening (#1), trunk lean (#2), arm swing (#3), pure stature (#4, |*ρ*_*H*_ | = 0.94), and pure body habitus (#12, |*ρ*_BMI_| = 0.80, |*ρ*_*H*_ | = 0.04).

Without any kinematic or anthropometric supervision, iPCF (*d* = 32, *α* = 5) isolated biomechanically interpretable contours (Figure 5b): stride opening (#1, *φR*^2^ = 0.50), trunk inclination (#2), arm swing (#3, speed AUC 0.63), pure stature (#4, |*ρ*_Height_| = 0.942, *φR*^2^ = 0.012), and pure body habitus (#12, |*ρ*_BMI_| = 0.798, |*ρ*_Height_| = 0.041, *φR*^2^ = 0.002). Table 1 summarizes the exact trade-off against 24,576-dimensional Glow `PCF-pv`: despite being 768–1,536× more compact, iPCF matched or exceeded Glow on anthropometric probes (*d* = 16 on every probe, *d* = 32 on weight and BMI; differences against Glow were not formally tested), reached height *R*^2^ = 0.904 from the top-6 contours alone (paired +0.401 over iNF at *d* = 32, *p <* 0.001), enabled closed-form stretch-weighted cycle distances without decoding (*ρ* = 0.414 vs. 0.084 for Euclidean Glow, 0.484 pullback), and spline PCF lowered pose interpolation error (9.49 vs. 12.74 px for unregularized spline NF, *p <* 0.001, maximum 39.0 px). Overall, Table 1 supports a clear practical choice: exact iPCF (*d* = 32) is the strongest general-purpose segmentation representation (matching bijective hard Dice while adding interpretable contours, stronger weight and BMI probes, and closed-form cycle distances, with *d* = 16 favoring maximal compactness, contour alignment, and height and sex probes), 32D spline PCF improves over RealNVP on keypoints while remaining bijective, and full-dimension Glow is preferable only when exact pixel-level invertibility or minimal boundary entropy is required.

### 3.6 Step-2 Window-Level Representations and Temporal PCF

Figure 6 and Table 2 summarize the controlled 2 × 2 step-2 1D convolutional flow comparison across step-1 front ends (`Glow` 64-PC vs. iPCF 32D) and step-2 regularization (`ISO` vs. `PCF-pv`) across all 1,288 held-out `WoJ` test windows. Under isotropic training, both front ends overfitted after 17,000–20,000 iterations (Figure 6a). Per-view temporal PCF eliminated validation overfitting in both regimes while simultaneously improving orthogonality, test density, and train–test generalization gap with zero likelihood trade-off: −0.119 combined bits/dim on `Glow` windows (−*Î* down 44–62%) and −0.154 combined bits/dim on compact 32-dimensional iPCF windows (half the segmentation parameters, −*Î* down 50–75%, segmentation gap −45%).

**Table 2:** Controlled 2 × 2 step-2 1D convolutional flow comparison (*W* = 20, 40,000 iterations, EMA weights). Top: held-out orthogonality (−*Î*, 240 test windows, 4,000 bootstrap resamples) and full-test bpd (1,288 windows, train–test gap in parentheses). Bottom: strict `seg`→`pose` retrieval (1,288 test windows, same-pass excluded, chance median rank 641.5).

| **A. Orthogonality and held-out density** |  |  |  |  |  |  |
| Front end | View | Model | −*Î* [95% CI] | Δ(−*Î*) vs. ISO [95% CI] | Test bpd (gap) | Δbpd |
|---|---|---|---|---|---|---|
| Glow<br>(64 PCs) | Pose (32 × 20) | ISO | 0.991 [0.977, 1.007] | — | 0.428 (+0.306) | — |
|  |  | PCF-pv | **0.551 [0.533, 0.569]** | **−0.441 [−0.453, −0.429]** (−44%) | **0.390 (+0.247)** | **−0.038** |
|  | Seg. (64 × 20) | ISO | 1.476 [1.457, 1.496] | — | 1.219 (+0.342) | — |
|  |  | PCF-pv | **0.560 [0.540, 0.580]** | **−0.917 [−0.942, −0.891]** (−62%) | **1.138 (+0.216)** | **−0.081** |
| iPCF<br>(32D, no PCA) | Pose (32 × 20) | ISO | 0.999 [0.984, 1.014] | — | 0.446 (+0.323) | — |
|  |  | PCF-pv | **0.498 [0.479, 0.517]** | **−0.501 [−0.514, −0.488]** (−50%) | **0.394 (+0.248)** | **−0.052** |
|  | Seg. (32 × 20) | ISO | 1.441 [1.410, 1.477] | — | 1.779 (+0.432) | — |
|  |  | PCF-pv | **0.360 [0.340, 0.382]** | **−1.081 [−1.114, −1.049]** (−75%) | **1.677 (+0.236)** | **−0.102** |
| **B. Strict cross-view retrieval (1,288 test windows, same-pass excluded)** |  |  |  |  |  |  |
| Space | Front end | Model | Top-1 (%) | Top-5 (%) | Median rank | Same-subj. Top-1 (%) |
| Aligned (*h*, 8D) | Glow (64 PCs) | ISO | 38.4 | 74.9 | 2.0 | 45.2 |
|  | Glow (64 PCs) | PCF-pv | 50.0 (+11.6<sup>*</sup>) | 83.6 (+8.7<sup>*</sup>) | 1.5 | 56.3 |
|  | iPCF (32D) | ISO | 37.7 | 71.0 | 2.0 | 45.3 |
|  | iPCF (32D) | PCF-pv | **55.7** (+18.1<sup>\*</sup>, +5.7<sup>†</sup>) | **86.2** (+15.2<sup>\*</sup>) | **1.0** | **63.2** |
| Ridge (*z*<sub>seg</sub> → *z*<sub>pose</sub>) | Glow (64 PCs) | ISO | 40.1 | 68.6 | 2.0 | 55.2 |
|  | Glow (64 PCs) | PCF-pv | 49.4 (+9.3) | 78.3 (+9.7) | 2.0 | 64.1 |
|  | iPCF (32D) | ISO | 45.3 | 70.7 | 2.0 | 59.9 |
|  | iPCF (32D) | PCF-pv | **57.1** (+11.8) | **81.4** (+10.7) | **1.0** | **70.2** |
| Ridge (raw input) | Glow (64 PCs) | Input windows | 70.2 | 91.2 | 1.0 | 74.1 |
|  | iPCF (32D) | Input windows | 82.5 | 95.9 | 1.0 | 85.7 |

<sup>\*</sup>Paired bootstrap PCF-pv − ISO 95% CI excludes zero (*p* < 0.001). <sup>†</sup>iPCF PCF-pv − Glow PCF-pv: +5.7 pp [+1.2, +10.2], *p* = 0.015. 2 × 2 interaction: +6.5 pp [+1.6, +11.5], *p* = 0.007.

**Figure 6:**
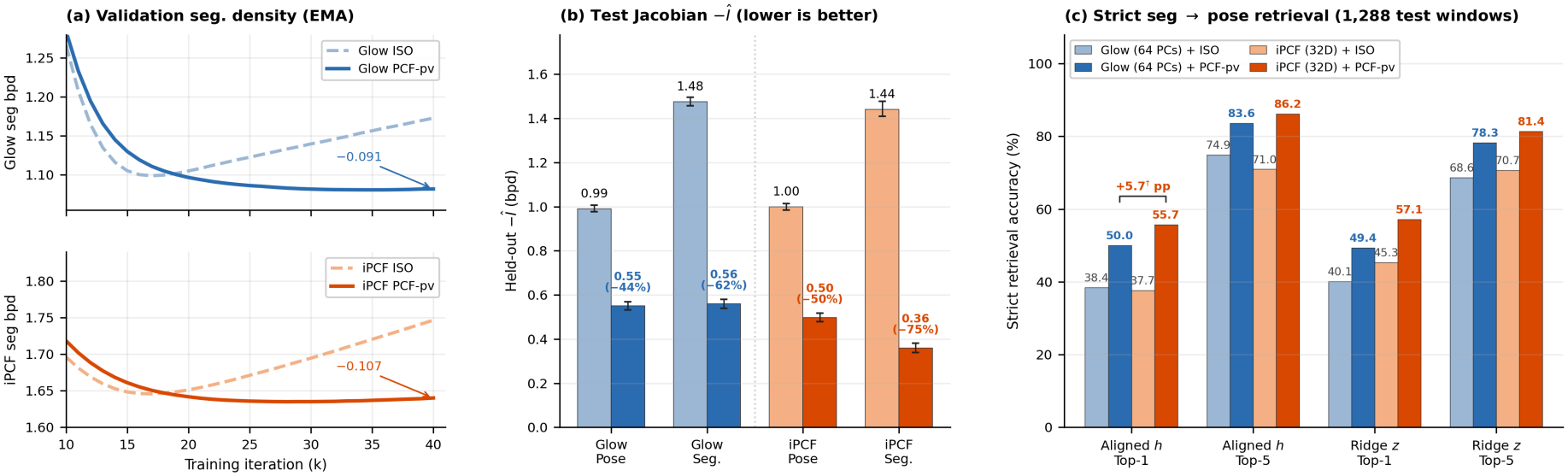
Controlled 2 × 2 step-2 1D convolutional flow comparison across step-1 front ends (`Glow` 64-PC vs. iPCF 32D) and step-2 regularization (`ISO` vs. `PCF-pv`, *W* = 20, `WoJ`). (a) EMA validation segmentation bits per dimension (10k–40k), showing `ISO` overfitting under both front ends while `PCF-pv` stays flat. (b) Held-out Jacobian non-orthogonality (− *Î*, 240 test windows, 95% CIs), reaching −75% on iPCF segmentation. (c) Strict `seg`→`pose` retrieval (1,288 test windows, same-pass excluded), showing super-additive gains when step-1 iPCF is paired with step-2 `PCF-pv` (+18.1 pp over `ISO`, *p <* 0.001, and +5.7 pp over `Glow PCF-pv`, *p* = 0.015).

Combining step-1 iPCF with step-2 temporal `PCF-pv` produced a super-additive gain in strict cross-view retrieval (Figure 6c and Table 2B, chance median rank 641.5). Feeding iPCF windows into an unregularized temporal flow (`ISO`) yielded no aligned-space gain (37.7% vs. 38.4% for `Glow ISO`) because temporal Jacobian shear re-entangled trajectories. Enabling temporal `PCF-pv` unlocked the cleaner step-1 manifold, jumping +18.1 percentage points (*p <* 0.001) to 55.7% top-1 and median rank 1.0 in aligned space (significantly outperforming `Glow PCF-pv` by +5.7 points, *p* = 0.015) and reaching 57.1% top-1 via latent ridge (70.2% same-participant top-1). The 2 × 2 interaction was significant (+6.5 points [+1.6, +11.5], *p* = 0.007). Linear ridge maps between the unmodeled input windows nonetheless remained stronger (70.2% and 82.5% top-1 for `Glow` and iPCF inputs, Table 2B), so the contribution of the aligned space lies in coupling invertible sequence densities rather than in outperforming direct regression.

On downstream linear probes (full breakdown in Supplementary Table S9), pairing iPCF with temporal `PCF-pv` achieved, among the four step-2 flow models, the strongest combined multiview (*z*_pose+seg_) walking-speed AUC (0.958, 100% paired accuracy across all 73 dual-speed participants), velocity (0.468, winsorized 0.514), weight (0.743), and BMI (0.690, 0.694 from *z*_seg_). Direct iPCF window inputs also surpassed `Glow` 64-PC inputs on velocity (0.584 vs. 0.537, exceeding raw pose 0.567) and BMI (0.806 vs. 0.770), while linear probes on the unwarped input windows outperformed those on the Gaussianized step-2 flow latents, as expected under nonlinear whitening.

## 4 Discussion

The primary value of normalizing flows in multiview gait analysis lies in invertibility, exact density, and latent geometry rather than outperforming raw inputs on single-frame linear regression. On overlap and sharpness metrics, decoded latent geometry outperformed observation-space operations: latent averages produced sharp phase references where pixel averages blurred, short-span linear interpolation beat pixel and PCA baselines without ghosting, and decoder pullback path lengths organized frames along the gait cycle far more faithfully than pixel or PCA distances (*ρ* = 0.490 vs. 0.317–0.337) without temporal supervision. Crucially, this organization emerges only through the decoder pullback metric, because whitening to an isotropic Gaussian weights detector noise equally with limb displacement (*ρ* = 0.084 for Euclidean latent distance), whereas pulling back the observation metric restores anatomical scale while keeping paths on the posture manifold. Optimizing true high-density pullback geodesics is a natural extension. Per-view principal component flow regularization [18] strengthened both steps by cutting Jacobian shear across all three bijective regimes (heel-strike, whole-cycle, and temporal windows) and eliminating density overfitting where it occurred (heel-strike pose flow and step-2 windows), while improving anthropometric decodability and cross-view alignment.

Contrasting full-dimension bijective flows against exact Riemannian injective PCF (iPCF) clarifies when each formulation is preferable. Because gait silhouettes lie on a 16–32D smooth manifold, a 24,576D bijective flow devotes over 99.8% of its coordinates to off-manifold variance, limiting stochastic PCF to a 12% segmentation gain. Restricting the flow to the learned smooth manifold enables exact *d* × *d* pullback geometry, cutting non-orthogonality by 19–22× (113× on pose splines), improving held-out likelihood at *α* = 1, isolating unsupervised stride, stature (|*ρ*| = 0.94), and BMI (|*ρ*| = 0.80) contours, matching or exceeding Glow on anthropometric probes, and supplying closed-form stretch-weighted cycle distances without decoding. Bijective Glow remains preferable when lossless pixel invertibility or minimal boundary entropy is required. Crucially, our step-2 2×2 experiment shows that step-1 manifold orthogonalization and step-2 temporal PCF are super-additive (retrieval interaction +6.5 points, *p* = 0.007): replacing the 64-PC Glow bottleneck with 32 exact iPCF contours halved step-2 segmentation parameters, eliminated non-invertible PCA truncation, cut non-orthogonality by 75%, lifted strict retrieval to 55.7% top-1 (median rank 1.0, +5.7 points over `Glow PCF-pv`), and strengthened combined walking-speed, velocity, and BMI probes. Although linear regression directly on step-1 iPCF windows remains stronger for standalone scalar prediction and linear cross-view retrieval because nonlinear Gaussian whitening in step 2 curves originally linear feature relationships, step 2 supplies capabilities unavailable from unmodeled windows, namely exact sequence densities without overfitting, invertible 20-sample trajectory reconstruction, and unsupervised cross-view dynamic alignment.

Several limitations and future extensions should be noted. Inputs come from existing detectors without confidence scores, and merging bilateral limb masks avoids 15% detector side disagreement at the cost of explicit bilateral asymmetry. Distances are in uncalibrated image pixels, gait events rely on ankle keypoints rather than force plates, and step-2 flows model latent trajectories rather than raw 3D spatiotemporal volumes. Health&Gait also provides additional visual modalities and subject variables not modeled here, including optical flow (`GMFlow` and `TVL1`), binary `YOLOv8` silhouettes, clothed (`WJ`) passes, and secondary attributes (age, physical-activity level, neck circumference, and post-walk heart rate). Incorporating optical flow as a third view could supply instantaneous limb motion to disambiguate swing versus stance phase from a single frame, and binary silhouettes offer a lighter single-channel alternative. However, each carries practical drawbacks in this dataset: optical-flow frames are stored as per-frame normalized color-wheel PNGs that discard absolute walking-speed scale (with `TVL1` additionally showing inter-limb noise compared with `GMFlow`), binary silhouettes omit internal anatomical boundaries needed for limb-specific contours and joint correspondence, and exact bijective flows encode jacket appearance by construction rather than enforcing clothing invariance. Each model was trained with a single seed, so bootstrap intervals reflect subject sampling but not training variability. Finally, Health&Gait is a single healthy cohort (79 test participants), so extending this framework to multi-site clinical cohorts with pathological gait asymmetry, unnormalized motion fields, and multi-seed replicates remains important future work.

## 5 Conclusion

We have introduced an open-source, latent-aligned multiview normalizing flow framework for paired keypoint and body-part segmentation gait video across postural and temporal scales. In step 1, bijective flows yield sharp normative phase references, ghost-free linear interpolation, and unsupervised pullback cycle metrics (*ρ* = 0.490), while exact Riemannian injective PCF (iPCF) and pose spline PCF cut non-orthogonality by 19–113×, isolate unsupervised stride, stature, and BMI contours, lower pose interpolation error (9.49 vs. 12.74 px unregularized), and match or exceed 24,576-dimensional Glow on anthropometric probes. In step 2, pairing compact 32-dimensional iPCF windows with per-view temporal PCF on 1D convolutional flows eliminates validation overfitting (−0.154 test bits/dim), cuts segmentation non-orthogonality by 75%, and delivers super-additive strict cross-view retrieval (55.7% top-1, median rank 1.0) alongside improved walking-speed and anthropometric probes.

## Data and Code Availability

Health&Gait is publicly available [10]. The bijective flow architectures, exact Riemannian injective PCF (`SmoothConvAE2D` and `RiemannianIPCF2D`), stochastic PCF penalty, and multiview trainer are implemented in ANTsNormalizingFlows (https://github.com/ANTsX/ANTsNormalizingFlows) and ANTsTorch (https://github.com/ANTsX/ANTsTorch). Subject partitions, frame and window manifests, model configurations, complete evaluation tables, and reproduction scripts for all experiments and figures are publicly available in the companion repository (https://github.com/ntustison/PiqueFlows).

