## Supplementary text for "Latent-Aligned Multiview Geometry for Postural and Dynamic Gait Analysis"


This supplement provides detailed validation tables, the three-way heel-strike principal component flow (PCF) ablation, quantitative phase-reference, interpolation, and cycle-metric tables, extended step-2 gait-parameter probes, and the complete exact Riemannian iPCF and pose spline PCF sweep referenced in the main manuscript.

#### S1 Validation-Only Step-2 Level Selection

Table S1 compares the three multiscale levels of the step-1 whole-cycle `PCF-pv` segmentation Glow strictly on the 40 held-out validation participants (5,583 frames), with principal components and linear probes fitted on the 279 training participants (39,182 frames) and zero inspection of the test partition. The coarsest level (L0) retained nearly four times the standardized variance in 64 principal components and outperformed L1 and L2 on every validation criterion.

Table S1: Validation-only step-2 level selection (279 training participants to 40 validation participants, zero test-set inspection). EVR: explained variance ratio of 64 standardized principal components.

| Level | Shape | Dim | PCA-64 EVR | Val Speed AUC | Val Height $R^2$ | Val Weight $R^2$ | Val BMI $R^2$ |
| --- | --- | --- | --- | --- | --- | --- | --- |
| L0 (selected) | $96 \times 8 \times 8$ | 6,144 | **0.661** | **0.848** | **0.763** | **0.850** | **0.737** |
| L1 | $24 \times 16 \times 16$ | 6,144 | 0.175 | 0.774 | 0.705 | 0.799 | 0.646 |
| L2 | $12 \times 32 \times 32$ | 12,288 | 0.170 | 0.752 | 0.731 | 0.690 | 0.535 |

#### S2 Three-Way Heel-Strike PCF View-Weighting Ablation

Before training the matched whole-cycle `WoJ` models, we calibrated per-view PCF weights in a controlled three-way ablation on heel-strike snapshots (18,094 paired frames across the same 398 participants, 60,000 iterations, batch size 32, seed 0, EMA weights): `ISO` ($\alpha_{\text{pose}} = \alpha_{\text{seg}} = 0$), `PCF-unif` ($\alpha_{\text{pose}} = \alpha_{\text{seg}} = 0.1$, $d = 1$), and `PCF-pv` ($\alpha_{\text{pose}} = 0.1, d_{\text{pose}} = 1$ and $\alpha_{\text{seg}} = 0.5, d_{\text{seg}} = 2$). Tables S2 and S3 report the held-out Jacobian orthogonality diagnostic and anthropometric probes. Under `ISO`, the 32-dimensional pose flow overfitted its held-out density after roughly 28,000 iterations (test latent standard deviations inflated up to 1.49). Uniform PCF eliminated pose overfitting and cut pose $-\widehat{I}$ by 56%, but changed segmentation $-\widehat{I}$ by only 7% and left segmentation weight and BMI probes unchanged. Increasing the segmentation penalty fivefold in `PCF-pv` doubled the segmentation orthogonality gain ($-17\%$), halved held-out VICReg projection MSE ($0.102 \rightarrow 0.050$, cosine similarity $0.919 \rightarrow 0.959$), and delivered paired gains over `PCF-unif` on both $z_{\text{seg}}$ and $z_{\text{pose+seg}}$ weight and BMI.

Table S2: Three-way heel-strike PCF orthogonality diagnostic ($-\widehat{I}$, bits/dim) and held-out continuous bits per dimension on 240 test frames across 77 participants at 60,000 iterations (EMA weights; segmentation encoded at dequantization bin centers, $u = 0.5$). Paired differences and 95% CIs relative to `ISO` use 4,000 subject-level cluster bootstrap resamples.

| View | Model | $-\widehat{I}$ [95% CI] | $\Delta(-\widehat{I})$ vs. `ISO` [95% CI] | bpd | $\Delta$bpd |
|---|---|---|---|---|---|
| Pose | `ISO` | 0.898 [0.882, 0.918] | — | 0.474 | — |
| | `PCF-unif` | 0.393 [0.383, 0.403] | −0.506 [−0.516, −0.495] (−56%) | 0.445 | −0.029 |
| | `PCF-pv` | 0.401 [0.390, 0.412] | −0.498 [−0.508, −0.488] (−55%) | 0.443 | −0.030 |
| Seg. | `ISO` | 0.081 [0.077, 0.086] | — | −5.946 | — |
| | `PCF-unif` | 0.076 [0.070, 0.081] | −0.005 [−0.009, −0.002] (−7%) | −5.943 | +0.004 |
| | `PCF-pv` | 0.067 [0.059, 0.075] | −0.014 [−0.021, −0.007] (−17%) | −5.931 | +0.015 |
| Sum | `ISO` | 0.980 [0.962, 1.000] | — | −5.473 | — |
| | `PCF-unif` | 0.468 [0.457, 0.480] | −0.511 [−0.522, −0.501] (−52%) | −5.498 | −0.025 |
| | `PCF-pv` | 0.468 [0.454, 0.483] | −0.512 [−0.523, −0.500] (−52%) | −5.488 | −0.015 |

Table S3: Three-way heel-strike anthropometric probe $R^2$ on 79 held-out test participants (60,000 iterations, EMA weights). Paired $\Delta R^2$ and 95% CIs use 4,000 subject-level bootstrap resamples. Bold entries mark 95% CIs excluding zero.

| Features | Target | `raw` | `ISO` | `PCF-unif` | `PCF-pv` | `PCF-pv` − `ISO` [95% CI] | `PCF-pv` − `PCF-unif` [95% CI] |
|---|---|---|---|---|---|---|---|
| $z_{\text{pose}}$ | Height | 0.883 | 0.852 | 0.877 | 0.873 | **+0.021 [0.007, 0.042]** | **−0.004 [−0.009, −0.001]** |
| | Weight | 0.619 | 0.563 | 0.607 | 0.612 | **+0.050 [0.014, 0.144]** | +0.005 [−0.013, 0.013] |
| | BMI | 0.455 | 0.387 | 0.452 | 0.458 | **+0.071 [0.028, 0.199]** | +0.006 [−0.017, 0.014] |
| $z_{\text{seg}}$ | Height | 0.882 | 0.898 | 0.903 | 0.910 | **+0.012 [0.001, 0.031]** | +0.007 [−0.002, 0.023] |
| | Weight | 0.925 | 0.788 | 0.788 | 0.828 | +0.040 [−0.009, 0.071] | **+0.039 [0.007, 0.103]** |
| | BMI | 0.877 | 0.716 | 0.709 | 0.761 | +0.045 [−0.007, 0.149] | **+0.052 [0.008, 0.176]** |
| $z_{\text{pose+seg}}$ | Height | 0.890 | 0.895 | 0.902 | 0.908 | **+0.014 [0.001, 0.034]** | +0.007 [−0.003, 0.021] |
| | Weight | 0.877 | 0.814 | 0.797 | 0.830 | +0.016 [−0.017, 0.061] | **+0.032 [0.001, 0.089]** |
| | BMI | 0.832 | 0.733 | 0.721 | 0.765 | +0.032 [−0.016, 0.131] | **+0.045 [0.004, 0.148]** |

### S3 Step-1 Quantitative References, Interpolation, and Cycle Metrics

Table S4 summarizes phase-bin reference overlap and sharpness across all 10,646 held-out `WoJ` test frames. Tables S5 and S6 report the complete held-out linear posture interpolation metrics (8-frame and 16-frame spans) and all four gait-cycle distance metrics.

Table S4: Quantitative evaluation of ten-bin phase references on 10,646 held-out `WoJ` test frames (79 participants, 95% subject-level bootstrap CIs).

| Model | Variant | Soft Dice [95% CI] | Hard Dice | RMSE | Entropy (bits) |
| --- | --- | --- | --- | --- | --- |
| Baseline | Pixel mean | 0.489 [0.483, 0.494] | 0.408 | 0.0712 | 0.0313 |
| `ISO` | Euclidean $f^{-1}(\bar{z})$ | 0.518 [0.508, 0.527] | 0.509 | 0.0850 | 0.0130 |
| `ISO` | Radially rescaled | 0.521 [0.511, 0.530] | 0.516 | 0.0898 | 0.0137 |
| `PCF-pv` | Euclidean $f^{-1}(\bar{z})$ | 0.520 [0.511, 0.529] | 0.511 | 0.0847 | 0.0135 |
| `PCF-pv` | Radially rescaled | 0.520 [0.510, 0.529] | 0.516 | 0.0883 | 0.0152 |

Table S5: Held-out linear posture interpolation (Lerp) averaged over $\alpha \in \{0.25, 0.50, 0.75\}$ across 790 quintets from 79 test participants (95% CIs from 1,000 subject-level bootstrap resamples).

| | | Segmentation view | | | | Pose view | |
| --- | --- | --- | --- | --- | --- | --- | --- |
| Span | Method | Soft Dice [95% CI] | Hard Dice | RMSE | Entropy (bits) | MPJPE (px) [95% CI] | PCK (%) |
| 8 frames | Direct obs. Lerp | 0.569 [0.561, 0.576] | 0.572 | 0.0721 | 0.0165 | 9.83 [9.37, 10.28] | 82.0 |
| | PCA-256 Lerp | 0.561 [0.554, 0.567] | 0.560 | 0.0702 | 0.0218 | — | — |
| | `ISO` Lerp | **0.591 [0.581, 0.601]** | **0.587** | 0.0740 | **0.0121** | 9.77 [9.26, 10.30] | 83.3 |
| | `PCF-pv` Lerp | 0.590 [0.580, 0.599] | 0.586 | 0.0737 | 0.0125 | **9.55 [9.02, 10.09]** | **84.0** |
| 16 frames | Direct obs. Lerp | 0.496 [0.490, 0.502] | 0.480 | 0.0837 | 0.0155 | **16.13 [15.53, 16.74]** | 66.5 |
| | PCA-256 Lerp | 0.492 [0.486, 0.498] | 0.474 | 0.0817 | 0.0207 | — | — |
| | `ISO` Lerp | 0.496 [0.489, 0.503] | **0.490** | 0.0873 | **0.0117** | 16.33 [15.64, 17.06] | 66.6 |
| | `PCF-pv` Lerp | **0.496 [0.490, 0.503]** | **0.490** | 0.0871 | 0.0121 | 16.26 [15.58, 16.95] | **67.1** |

Table S6: Spearman correlation between half-cycle phase separation $\delta$ and pairwise distance on 1,975 within-cycle `WoJ` test pairs (79 participants, 2,000 bootstrap resamples). Values show `PCF-pv` with `ISO` overall $\rho$ in parentheses.

| Distance | $\rho$ (`ISO`) | 95% CI | Within-subj. med. $\rho$ |
| --- | --- | --- | --- |
| Pullback, straight (Lerp, $K = 8$) | **0.490** (0.488) | 0.445–0.531 | **0.535** |
| Principal components (64) | 0.337 | 0.287–0.384 | 0.354 |
| Pixels | 0.317 | 0.269–0.365 | 0.353 |
| Euclidean (latent) | 0.084 (0.080) | 0.038–0.131 | 0.088 |

### S4 Step-1 Whole-Cycle Bijective PCF Diagnostics and Probes

Table S7 reports the full held-out PCF diagnostic and paired anthropometric bootstrap contrasts for the matched step-1 whole-cycle `WoJ` models (`ISO` vs. `PCF-pv`, 75,000 iterations).

### S5 Exact Riemannian iPCF and Pose Spline PCF Detailed Sweep

Table S8 reports the complete $\alpha \in \{0, 1, 5\}$ sweep for 32-dimensional `Pose Spline PCF` and 2D segmentation Riemannian iPCF ($d \in \{16, 32\}$), including image-space linear PCA vs. convolutional autoencoder

Table S7: Whole-cycle `WoJ` step-1 comparison (`ISO` vs. `PCF-pv`, 75,000 iterations, EMA weights). Paired CIs use 4,000 subject-level cluster bootstrap resamples, with bold marking 95% CIs excluding zero.

| **A. Orthogonality and held-out density (240 test frames, 74 participants)** | | | | | |
|---|---|---|---|---|---|
| View | Model | $-\widehat{I}$ [95% CI] | $\Delta(-\widehat{I})$ vs. `ISO` [95% CI] | bpd | $\Delta$bpd |
| Pose | `ISO` | 0.772 [0.758, 0.788] | — | 0.516 | — |
| | `PCF-pv` | **0.293 [0.282, 0.305]** | **−0.479 [−0.488, −0.471]** (−62%) | 0.510 | −0.006 |
| Seg. | `ISO` | 0.072 [0.067, 0.076] | — | −5.969 | — |
| | `PCF-pv` | **0.063 [0.056, 0.071]** | **−0.009 [−0.013, −0.004]** (−12%) | −5.953 | +0.015 |
| Sum | `ISO` | 0.844 [0.829, 0.860] | — | −5.453 | — |
| | `PCF-pv` | **0.356 [0.343, 0.370]** | **−0.488 [−0.497, −0.479]** (−58%) | −5.443 | +0.009 |
| **B. Subject-level anthropometric probe $R^2$ (79 test participants, test VICReg MSE $0.117 \to 0.063$)** | | | | | |
| Features | Target | `raw` | `ISO` | `PCF-pv` | `PCF-pv` − `ISO` [95% CI] |
| $z_{\text{pose}}$ | Height | 0.898 | 0.893 | 0.890 | −0.002 [−0.016, 0.009] |
| | Weight | 0.625 | 0.616 | 0.624 | +0.008 [−0.029, 0.040] |
| | BMI | 0.437 | 0.446 | 0.462 | +0.017 [−0.015, 0.097] |
| $z_{\text{seg}}$ | Height | 0.868 | 0.895 | 0.902 | +0.006 [−0.003, 0.019] |
| | Weight | 0.890 | 0.794 | **0.831** | **+0.037 [0.001, 0.063]** |
| | BMI | 0.858 | 0.729 | **0.778** | **+0.049 [0.020, 0.105]** |
| $z_{\text{pose+seg}}$ | Height | 0.871 | 0.895 | 0.903 | +0.008 [−0.002, 0.023] |
| | Weight | 0.890 | 0.806 | **0.834** | **+0.028 [0.000, 0.059]** |
| | BMI | 0.832 | 0.745 | **0.785** | **+0.039 [0.014, 0.107]** |

test reconstructions, Gaussian manifold baselines, and paired subject-level bootstrap anthropometric contrasts (iPCF $\alpha = 5$ vs. iNF $\alpha = 0$) across the 79 held-out `WoJ` test participants.

### S6 Step-2 Downstream Linear Probes (Primary and Extended)

Table S9 reports primary and extended step-2 downstream linear probes across both front ends (`Glow` 64-PC and iPCF 32D), including walking-speed classification, OptoGait/MuscleLAB velocity, cadence, secondary temporal-spatial gait parameters, winsorized targets (1st–99th development percentiles), and subject-level weight and BMI.

Table S8: Detailed step-1 exact Riemannian iPCF and 32D `Pose Spline PCF` sweep on `cycle64 WoJ`. Top: held-out manifold log-likelihood per dimension ($\log p_{\mathcal{M}}/d$), exact non-orthogonality ($I_{\mathcal{P}}/d$), and contour-to-eigendirection alignment. Bottom: paired anthropometric $\Delta R^2$ (iPCF $\alpha = 5$ minus iNF $\alpha = 0$, 4,000 subject-level bootstrap resamples, bold marks 95% CI excluding zero).

**A. Held-out density, orthogonality, and contour alignment**

| View (Recon $R^2$ / hard Dice) | Model | $\alpha$ | Val $\log p_{\mathcal{M}}/d$ | Test $\log p_{\mathcal{M}}/d$ | $I_{\mathcal{P}}/d$ | Align. (diag / top-5) |
|---|---|---|---|---|---|---|
| Pose ($d = 32$, exact) | Gaussian | — | −0.157 | −0.199 | 0.000 | — |
| | `NF` | 0 | +0.126 | +0.078 | 1.386 | 0.086 / 0.332 |
| | `PCF` | 1 | +0.236 | +0.204 | 0.066 | 0.699 / 0.795 |
| | `PCF` | 5 | +0.184 | +0.154 | **0.012** | **0.895** / **0.944** |
| Seg. ($d = 16$)<br>AE 0.900 / 0.913 (PCA 0.566 / 0.715) | $\text{Gaussian}_{\text{AE}}$ | — | −2.712 | −2.721 | — | — |
| | iNF | 0 | −2.506 | −2.533 | 0.838 | 0.162 / 0.358 |
| | iPCF | 1 | −2.500 | −2.527 | 0.108 | 0.601 / 0.777 |
| | iPCF | 5 | −2.559 | −2.580 | **0.038** | **0.778** / **0.874** |
| Seg. ($d = 32$)<br>AE 0.950 / 0.943 (PCA 0.698 / 0.807) | $\text{Gaussian}_{\text{AE}}$ | — | −1.977 | −1.980 | — | — |
| | iNF | 0 | −1.710 | −1.740 | 1.241 | 0.089 / 0.353 |
| | iPCF | 1 | −1.677 | −1.703 | 0.158 | 0.440 / 0.779 |
| | iPCF | 5 | −1.738 | −1.766 | **0.066** | **0.627** / **0.850** |

**B. Paired anthropometric contrasts on 79 test participants (iPCF $\alpha = 5$ − iNF $\alpha = 0$)**

| Model | Subset | Target | iNF $R^2$ | iPCF ($\alpha = 5$) $R^2$ | $\Delta R^2$ [95% CI] | $p$-value |
|---|---|---|---|---|---|---|
| Seg iPCF ($d = 16$) | top-6 | Height | 0.711 | **0.904** | **+0.193 [+0.125, +0.290]** | $< 0.001$ |
| | full $z$ | Height | 0.882 | **0.906** | **+0.024 [+0.007, +0.044]** | 0.007 |
| | full $z$ | Weight | 0.796 | **0.847** | **+0.051 [+0.012, +0.073]** | 0.006 |
| | full $z$ | BMI | 0.766 | 0.802 | +0.036 [−0.017, +0.056] | 0.163 |
| Seg iPCF ($d = 32$) | top-6 | Height | 0.503 | **0.904** | **+0.401 [+0.266, +0.568]** | $< 0.001$ |
| | top-6 | Weight | 0.268 | **0.505** | **+0.237 [+0.049, +0.375]** | 0.015 |
| | full $z$ | Height | 0.853 | **0.886** | **+0.033 [+0.009, +0.058]** | 0.009 |
| | full $z$ | Weight / BMI | 0.805 / 0.790 | 0.845 / 0.819 | +0.040 / +0.029 | 0.169 / 0.324 |

Table S9: Step-2 downstream linear probes on the 79 held-out test participants (1,288 `WoJ` windows, 73 with both speeds). Top: primary speed AUC (paired accuracy %), recorded [winsorized] velocity and cadence, and anthropometry across both front ends. Bottom: extended `Glow` probes including 256-PC capacity (`k256`) and secondary OptoGait targets. In the top panel, bold marks the best step-2 flow-latent value per column within each feature set (recorded targets).

**A. Primary downstream linear probes (both front ends, 64-PC ridge protocol)**

| Features | Model | Speed AUC (paired %) | Velocity $R^2$ | Cadence $R^2$ | $\Delta$Vel. $R^2$ | Weight $R^2$ | BMI $R^2$ |
|---|---|---|---|---|---|---|---|
| Pose | `raw` | 0.972 (98.6) | 0.567 | 0.314 | 0.192 | 0.690 | 0.567 |
| | `Glow ISO` | 0.870 (97.3) | 0.288 [0.299] | 0.223 | 0.024 | 0.557 | 0.412 |
| | `Glow PCF-pv` | 0.874 (97.3) | 0.316 [0.345] | 0.224 | 0.033 | 0.571 | 0.406 |
| | iPCF `ISO` | 0.867 (97.3) | 0.277 [0.280] | 0.206 | **0.035** | 0.571 | **0.428** |
| | iPCF `PCF-pv` | **0.889 (100)** | **0.326** [0.342] | **0.246** | 0.009 | **0.573** | 0.395 |
| Seg. | `raw` (`Glow` / iPCF) | 0.956 / 0.949 (100) | 0.537 / 0.584 | 0.281 / 0.276 | 0.191 / 0.149 | 0.834 / 0.844 | 0.770 / 0.806 |
| | `Glow ISO` | **0.943 (100)** | **0.520** [0.524] | **0.295** | **0.127** | **0.735** | 0.656 |
| | `Glow PCF-pv` | 0.942 (100) | 0.506 [0.511] | 0.268 | 0.100 | 0.725 | 0.664 |
| | iPCF `ISO` | 0.892 (98.6) | 0.412 [0.458] | 0.212 | 0.025 | 0.712 | 0.679 |
| | iPCF `PCF-pv` | 0.895 (98.6) | 0.440 [0.493] | 0.233 | 0.024 | 0.716 | **0.694** |
| Pose+Seg. | `raw` (`Glow` / iPCF) | 0.978 / 0.983 (100) | 0.589 / 0.616 | 0.305 / 0.296 | 0.215 / 0.149 | 0.842 / 0.855 | 0.781 / 0.826 |
| | `Glow ISO` | 0.930 (100) | 0.457 [0.473] | **0.287** | **0.086** | 0.732 | 0.652 |
| | `Glow PCF-pv` | 0.936 (98.6) | 0.448 [0.475] | 0.258 | 0.071 | 0.734 | 0.668 |
| | iPCF `ISO` | 0.943 (100) | 0.431 [0.465] | 0.230 | 0.036 | 0.731 | 0.682 |
| | iPCF `PCF-pv` | **0.958 (100)** | **0.468** [0.514] | 0.258 | 0.024 | **0.743** | **0.690** |

**B. Extended `Glow` secondary and winsorized targets**

| Features | Model | Vel. (win.) | Cad. (win.) | Vel. (k256, win.) | Stride / Step | MonoSP | BiSP |
|---|---|---|---|---|---|---|---|
| Pose | `raw` | 0.561 | 0.322 | 0.572 | 0.185 / 0.158 | 0.408 | 0.400 |
| | `ISO` | 0.299 | 0.234 | 0.419 | 0.092 / 0.096 | 0.198 | 0.240 |
| | `PCF-pv` | 0.345 | 0.235 | 0.426 | 0.087 / 0.087 | 0.207 | 0.251 |
| Seg. | `raw` | 0.545 | 0.286 | 0.589 | 0.194 / 0.161 | 0.298 | 0.370 |
| | `ISO` | 0.524 | 0.306 | 0.526 | 0.186 / 0.163 | 0.287 | 0.287 |
| | `PCF-pv` | 0.511 | 0.277 | 0.542 | 0.183 / 0.151 | 0.254 | 0.287 |
| Pose+Seg. | `raw` | 0.596 | 0.312 | — | 0.211 / 0.180 | 0.391 | 0.429 |
| | `ISO` | 0.473 | 0.305 | — | 0.171 / 0.147 | 0.234 | 0.266 |
| | `PCF-pv` | 0.475 | 0.277 | — | 0.169 / 0.144 | 0.213 | 0.255 |
